# A neocortical-hippocampal network model of memory replay

**DOI:** 10.64898/2026.12.22.776030

**Authors:** Lucie Fontaine, Frédéric Alexandre

**Affiliations:** Centre Inria de l’université de Bordeaux, Talence, France; Laboratoire Bordelais de Recherche en Informatique (LaBRI), Talence, France; Institut des Maladies Neurodégénératives (IMN), Bordeaux, France

## Abstract

The neocortex and the hippocampus are two complementary learning systems, which interact during memory construction and consolidation. The hippocampus quickly stores experiences using sparse, pattern-separated representations, which minimize interference between experiences. The neocortex slowly learns regularities from experience using dense, overlapping representations that allow it to generalize. The hippocampus replays the stored experiences back to the neocortex, where they are slowly transformed into semantic memory during memory consolidation. Recent work indicates that replay in the hippocampus not only recapitulates past experiences, but also generates novel experiences, suggesting the idea that replay is also a generative process. These two forms of replay were implemented in neural networks as “experience replay” and “generative replay”. Whereas replay is thought to originate in CA3, where the memories are supposed to be stored, it is not clear how the sparse, pattern-separated representations in CA3 could support the generation of novel experiences, which would require a degree of generalization. We propose a computational model of the hippocampus, connected to a predictive coding model of the neocortex, to study the origin of memory replay in the hippocampus. We find that the nature of the representations in CA3 is well suited to fast storage, but comes at the cost of not being able to generalize, limiting its ability to generate novel patterns. On the contrary, we observe that CA1 gradually extracts the structure from experiences, much like the neocortex, enabling it to generalize across experiences and thus to generate novel patterns. These findings suggest that complementary learning pathways within the hippocampus support its dual role in memorization and generalization, providing a plausible implementation of experience replay and generative replay in the hippocampus.

**Author summary:** The hippocampus is important for episodic memory. A consensus has emerged over the years on the role of each hippocampal subfield in memory storage and recall. In particular, the CA3 region is thought to store memories using a sparse, pattern-separated code that minimizes interference between the patterns. After storage, memories in the hippocampus are replayed in the neocortex for memory consolidation. In neural networks, “experience replay” was shown to prevent catastrophic interference in continual learning settings. Replay is also thought to originate from CA3, due to its abundant recurrent, excitatory connections. Recent studies indicate that replay in the hippocampus not only recapitulates past experiences but also generates novel ones. This suggests that replay is also a generative process, which was implemented in neural networks as “generative replay”. However, how this form of replay arises in the hippocampus remains unclear. To address this issue, we propose a neocortical-hippocampal network model to study memory replay in the hippocampus. We find that whereas CA3 memorizes experiences, CA1 is more cortex-like and generalizes across experiences. As a result, we show that CA1 is more suited to generate novel experiences. Our work suggests that the hippocampus may implement experience and generative replay in complementary learning pathways.

## Introduction

The Complementary Learning Systems (CLS) theory proposes a clear picture of the individual roles of the neocortex and the hippocampus [1]. The neocortex uses dense, overlapping representations to slowly learn the common structure across experiences, also called semantic memory, allowing it to generalize to new experiences. The neocortex, on its own, would suffer from catastrophic interference when continuously learning new tasks, as new experiences interfere with the knowledge learned from previous ones. The hippocampus continually stores experiences and replays past experiences during ongoing exposure to new experiences, so that new experiences are gradually integrated in the neocortex without interfering with previous knowledge. The hippocampus uses a sparse, pattern-separated code which minimizes the overlap between representations, allowing it to quickly store experiences, which constitute episodic memory. However, this coding style comes at the cost of not discovering common structure across experiences, limiting the hippocampus’s ability to generalize. Stored experiences can later be recalled by the hippocampus based on a cue. Therefore, the CLS theory assigns the role of memorization to the hippocampus and the role of generalization to the neocortex.

Seminal work by Rao and Ballard, rooted in empirical studies of the visual cortex, suggests that representations in the neocortex may arise from an efficient, predictive coding strategy [2]. Indeed, predictive coding networks (PCNs) trained on natural images exhibit both classical and extra-classical receptive field effects which were observed in the visual cortex. Friston later showed that these networks align closely with the neocortex’s architecture and information processing, establishing predictive coding as a compelling framework for understanding cortical computation [3]. More recently, Salvatori et al. found that PCNs can be trained to store patterns and retrieve them based on cues [4]. At first sight, this result appears to contradict the CLS theory. Indeed, dense, overlapping representations in the neocortex are prone to interference, limiting the ability of the neocortex to memorize experiences. To solve this contradiction, we proposed a predictive coding model of the neocortex and observed that an overparameterized model trained on a small training set can indeed recall the training patterns, but it does so by overfitting [5]. Indeed, if the number of patterns is small enough, the model can have enough capacity to memorize them despite the interference existing among the dense, overlapping representations. However, the number of examples is too small to allow it to generalize. As the training set size increases, the recall performance of the model quickly deteriorates, whereas its generalization performance improves. Indeed, because of the interference between the representations, the model is no longer able to recall them, but it can use the common structure extracted from these examples to generalize. This trade-off between memorization and generalization suggests that the neocortex may not be able to memorize experiences if its role is to generalize.

Located at the apex of the neocortical hierarchy [6], the hippocampus receives input from the entorhinal cortex, which combines representations from different high-level neocortical areas of different sensory modalities, through forward connections (Fig. 1a). Marr proposed that the hippocampus stores memories with the Hebb rule, in a model which was later called the “Hebb-Marr” model [7]. This model provided a framework for associating the mechanisms underlying episodic memory to the anatomy of the hippocampus. This framework has influenced the development of several theories [1, 8] of hippocampal involvement in episodic memory. According to this framework, memories are stored in the recurrent connections of CA3, which forms an autoassociative network. Therefore, representations in CA3 must be well separated for storage. The dentate gyrus (DG) is thought to decorrelate the inputs from the entorhinal cortex (EC) with a sparse, pattern-separated code, supported by a large number of neurons and high levels of inhibition. Whereas the mossy fiber inputs from DG to CA3 are involved in the initial formation of an episodic memory, its subsequent recall from a cue may ultimately depend on the perforant path from EC to CA3.

**Fig 1.**
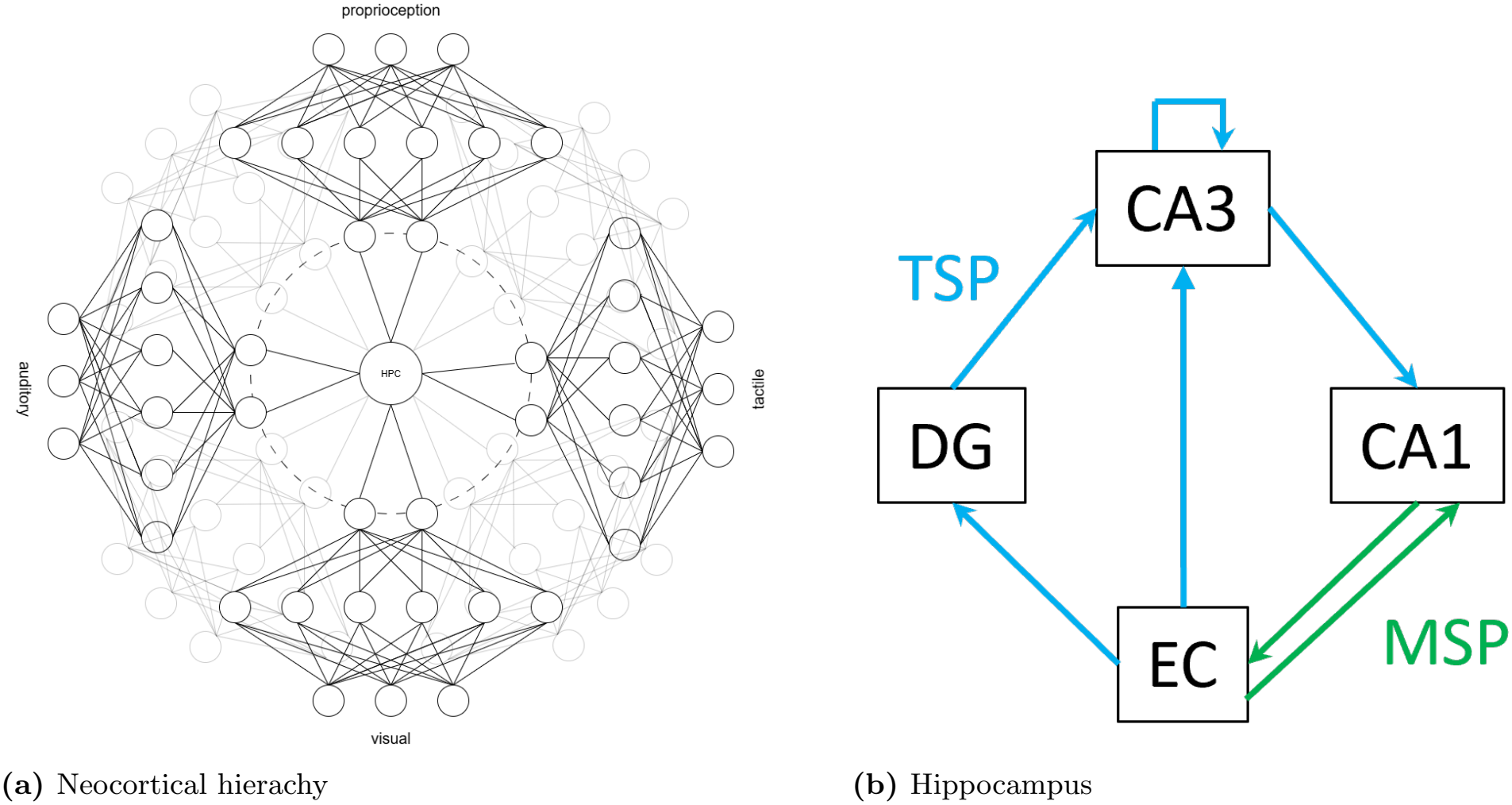
The hippocampus is located at the apex of the neocortical hierarchy. (a) The high-level representations in neocortical areas corresponding to different sensory modalities are combined in the entorhinal cortex (represented as the dotted circle), which is the input to the hippocampus (HPC). (b) Connections of the hippocampus with the entorhinal cortex (EC). The monosynaptic pathway (MSP) and the trisynaptic pathway (TSP) are represented in green and blue, respectively.

The role of CA1 is more debated, but because it links CA3 back to EC (Fig 1b), it is traditionally thought to translate the sparse, pattern-separated representations in CA3 into the denser, overlapping representations in the EC. The CA1 region is connected to the EC via two pathways (Fig 1b): the monosynaptic pathway (MSP) and the trisynaptic pathway (TSP). In the CLS framework, the bidirectional connections in the MSP are learned slowly to learn a stable correspondence between patterns in CA1 and EC. To translate the pattern-separated representations in CA3 back into the EC, CA1 must form invertible representations of the EC that can recreate the EC pattern from which the CA1 pattern originated. This framework accords well with the hippocampal memory indexing theory. According to this theory, the hippocampus forms an index of neocortical areas activated by experienced events, such that the reactivation of the hippocampal index serves to reactivate the corresponding neocortical activity, resulting in the experience of remembering [9]. This index would correspond to the sparse, pattern-separated representation of an event in CA3.

While the Hebb-Marr framework accounts for memory storage and retrieval, it does not capture hippocampal replay. Replay occurs during sharp-wave ripples (SWRs), which consist of sharp waves and their associated ripples. Models based on the Hebb-Marr framework are standard artificial neural networks (ANNs) with a rate code [10, 11], which do not naturally capture the mechanisms of SWRs, contrary to spiking neural networks [12–14]. Indeed, SWRs are thought to originate from CA3, whose recurrent, excitatory collaterals spontaneously give rise to synchronized population bursts. The bursts, which propagate to CA1 and the EC, are hypothesized to transfer the stored representations to the neocortex for consolidation [15].

More recently, a growing body of experimental evidence indicates that replay not only recapitulates past experiences, but also generates novel ones. This suggests that replay may be involved in planning and imagination, beyond memory consolidation. Indeed, in humans, the same brain regions engaged in remembering the past seem to activate when imagining the future [16]. In navigation tasks, the hippocampus of rats was shown to generate sequences of activity that reflect never-experienced trajectories [17]. These observations have led to the idea that hippocampal replay can also be a generative process, called “generative replay”, which corresponds to sampling from a generative model [18]. Similar to “experience replay”, which refers to the replay of stored experiences, “generative replay” has found successful application in machine learning in online and continual learning settings [19, 20].

Our previous work showed that predictive coding accounts for experience replay and generative replay in the neocortex [21]. However, how generative replay arises in the hippocampus was not, to our knowledge, explained in the literature. In particular, it is unclear how the sparse, pattern-separated representations in CA3, which are thought to enable the hippocampus to memorize experiences, can generalize to generate novel experiences. Computational work within the CLS framework suggests that the hippocampus itself may include complementary learning systems in the TSP and MSP [22]. Indeed, the CA1 region, which is denser and more overlapping than CA3, was shown to learn regularities [22, 23]. Moreover, CA1 may be able to generate SWRs without CA3 input. Indeed, blockade of CA3 output in the mutant mice reduces the frequency of CA1 ripples and the occurrence of replay, but ripples and replay were still observed in CA1 [24]. Therefore, we hypothesize that while CA3 replays past experiences, CA1 may be responsible for the generation of novel experiences during replay. To test this hypothesis, we propose a neocortical-hippocampal network model of memory replay, which combines our previous PCN model of the neocortex [21] with a novel ANN model of the hippocampus. We observe that the trade-off between memorization and generalization limits the ability of CA3 to generate new patterns. Indeed, experiments show that complementary learning pathways in the TSP and MSP respectively support experience replay and generative replay. The TSP memorizes patterns and allows CA3 to recall and replay past experiences, whereas the MSP generalizes and enables CA1 to generate new experiences.

## Materials and methods

### General architecture and function

Our neocortical-hippocampal network model combines a PCN model of the neocortex [21] and an ANN model of the hippocampus (Fig 2), which are presented in more detail in the next sections. As described previously [21], the PCN model is made of 3 layers, corresponding to the lateral geniculate nucleus (LGN), the visual cortex (VC), and the entorhinal cortex (EC). The EC, which is the top layer of the PCN model, is the input/output region of the hippocampus model. The model of the hippocampus consists of the subfields DG, CA3, and CA1.

**Fig 2.**
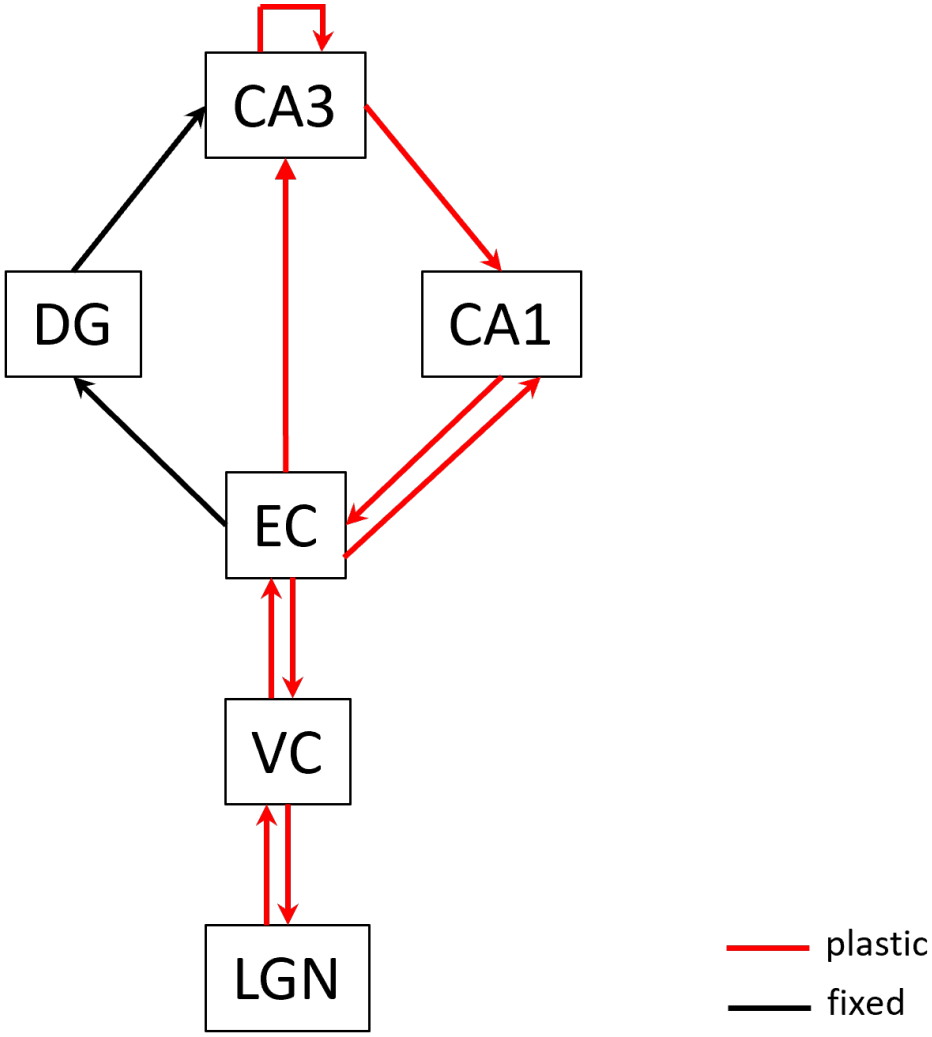
Neocortical-hippocampal network model. Black arrows represent fixed, random connections, whereas red arrows represent plastic connections. LGN: lateral geniculate nucleus, VC: visual cortex.

Functionally, the hippocampus model can be seen as an autoencoder, with input and output in EC and a bottleneck layer in CA3. The encoder recodes the dense, overlapping representations from the EC into sparse, pattern-separated representations in CA3, via DG. The decoder translates the representations in CA3 back into the cortical representations in EC, via CA1. This is ensured by the creation of invertible representations of EC in CA1, as in the CLS framework. Patterns obtained with the encoder are stored in the CA3 autoassociative network. The direct perforant pathway to CA3 is used for pattern completion when the network is presented with distorted versions of stored patterns.

All hippocampal subfields in our model have sparse activity and continuous firing rates, except CA3, which has sparse binary activity because we model it as a Hopfield network. Sparseness is enforced by a k-winners-take-all (kWTA) mechanism [25, 26], which ensures that only the top *k* active neurons are on. Indeed, the bias is omitted, and the (*k* + 1)-highest activity in the layer is subtracted from the activity of each neuron before applying a ReLU or Heaviside function. The value of *k* is determined by the level of sparseness *p* of each region, i.e., the proportion of neurons that are active for a given input, such that *k* = *pN* . Low levels of sparseness *p* ≪ 1 correspond to sparse patterns. The levels of sparseness of hippocampal subfields are taken from the literature [22] and summarized in Table 1.

**Table 1.**
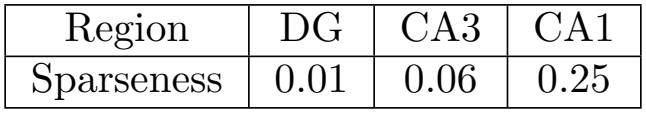
Levels of sparseness of the regions in the hippocampal model, taken from the literature.

### Predictive coding network

The PCN model of the neocortex is based on a hierarchical generative model [3] with *L* = 2 layers

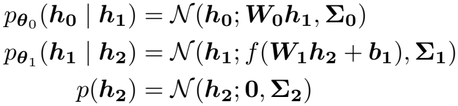

where ***h***_**0**_, ***h***_**1**_, ***h***_**2**_ are the states, ***θ***_0_ = ***W***_**0**_ and ***θ***_1_ = (***W***_**1**_, ***b***_**1**_) are the parameters and *f* is a nonlinearity. This choice is discussed in our previous work [21]. Recognition is assumed to be deterministic, such that

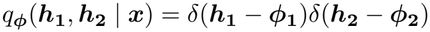

where ***ϕ*** = (***ϕ***_**1**_, ***ϕ***_**2**_) is an estimate of the causes of the input ***x***.

The variational free energy for an input ***x*** is

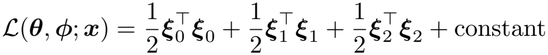

where we have defined

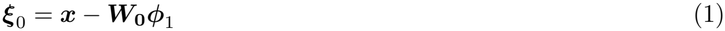

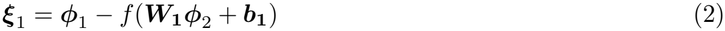

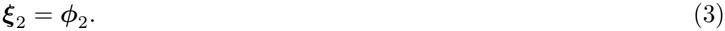

Let us consider a dataset 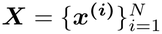 of *N* i.i.d. samples of a continous variable ***x***. The variational free energy of the dataset ***X*** can be estimated based on minibatches

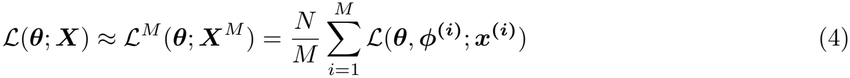

where the minibatch 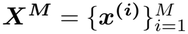 of size *M* is randomly drawn from the dataset ***X***.

Given a minibatch ***X***^***M***^, the latent states 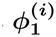 and 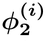 are updated during *T* iterations for each datapoint ***x***^**(*i*)**^ to minimize the variational free energy *L*(***θ, ϕ***^**(*i*)**^; ***x***^**(*i*)**^). For a vector **v**, we note diag[**v**] the diagonal matrix with **v** in its diagonal. The update rules for the two layers in our model are

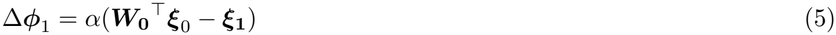

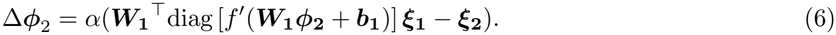

where *α* is the inference rate.

Then, the parameters ***θ***_**0**_ = ***W***_**0**_ and ***θ***_**1**_ = (***W***_**1**_, ***b***_**1**_) are updated once to minimize the estimate *L*^*M*^ (***θ***; ***X***^***M***^ ) given in equation 4. Thus, the learning rules can be calculated from the sum of gradients 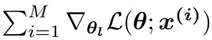

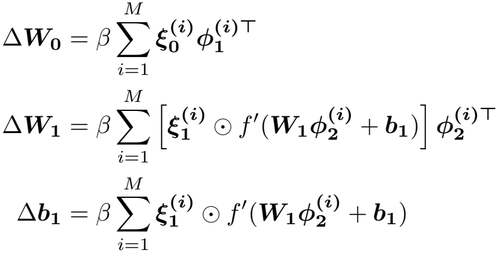

where ⊙ is the element-wise product and *β* is the learning rate.

These inference and learning rules can be seen as local computations in a neural network, which we map onto the visual pathway of the brain (Fig 3). In particular, the learning rules are Hebbian, because they depend on the presynaptic and postsynaptic activities.

**Fig 3.**
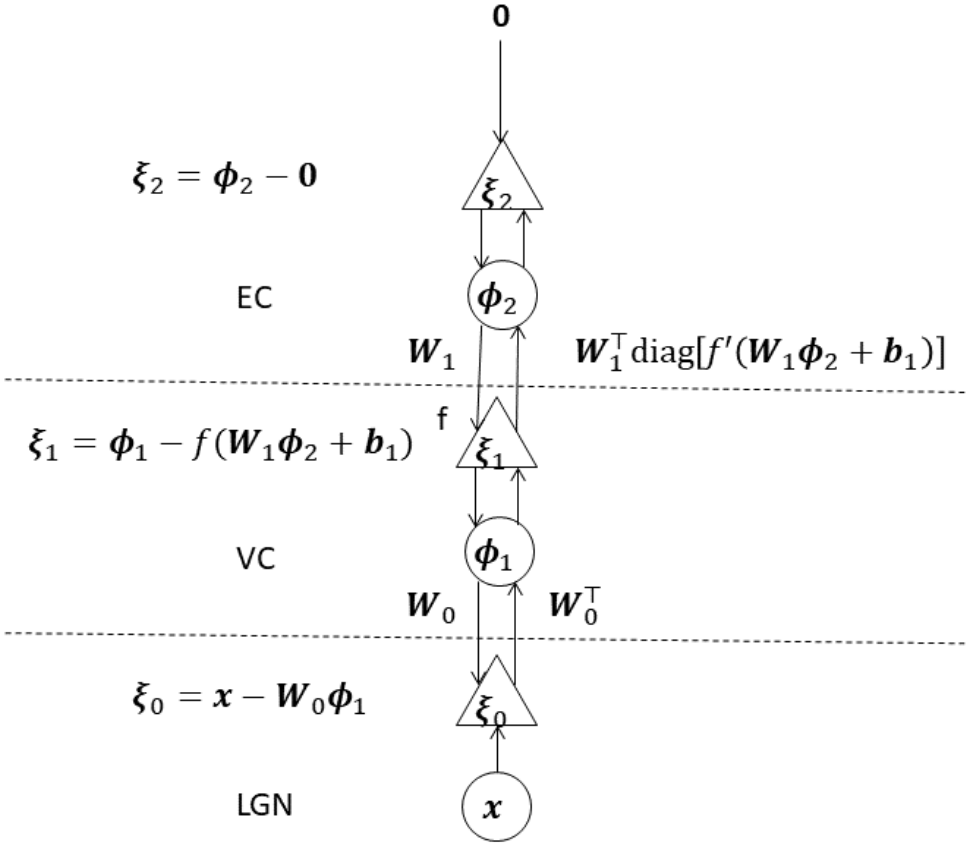
PCN with 3 levels mapped to lateral geniculate nucleus (LGN), visual cortex (VC), and entorhinal cortex (EC). Each node corresponds to multiple neurons. Circle nodes correspond to units ***ϕ***_***l***_ and triangle nodes correspond to error units ***ξ***_***l***_. Each connection between nodes corresponds to a fully connected network, with excitatory connections in the upward direction and inhibitory connections in the downward direction. We consider the topmost prediction to be 0, to have a standard normal distribution as a prior.

### k-Sparse Autoencoder

The EC-CA1 network is a shallow autoencoder, which is trained to reconstruct its inputs in EC by learning compressed representations in CA1. Due to the sparseness of CA1, we model the network as a k-sparse autoencoder. The encoder of this network maps the input ***h***_EC_ = ***h***_**2**_ to the hidden representation

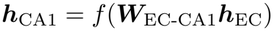

where *f* is an activation function based on the kWTA mechanism described above. This representation is then mapped to the output in EC using

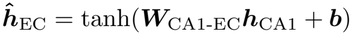

where the tanh activation function is used because the activity in EC is distributed as a standard Gaussian. Weights ***W***_EC-CA1_ and ***W***_CA1-EC_ are optimized to minimize the mean squared error over the training set

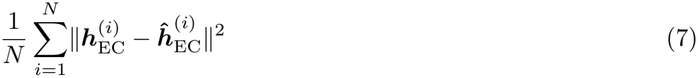

using backpropagation.

### Heteroassociations

Regions in the hippocampus model are fully connected. Connections between EC and DG and between DG and CA3 are fixed and random to ensure pattern separation. Their weights are sampled i.i.d. from a normal distribution with mean 0 and standard deviation 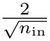 where *n*_in_ is the size of the input layer [27].

Connections between EC and CA3 and between CA3 and CA1 are plastic. The weights are learned with Hebbian descent, a biologically plausible learning rule that performs significantly better than the Hebb rule and the covariance rule in general, as well as the delta rule, or gradient descent, in continual learning [28]. The learning rule is defined as

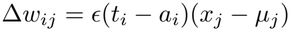

where *x*_*j*_ and *µ*_*j*_ are respectively the input activity and its mean value, and *t*_*i*_ and *a*_*i*_ are respectively the target and predicted output activities. Therefore, the weight update of Hebbian descent corresponds to that of the delta rule, except that the derivative of the activation function is omitted. The targets for CA3 and CA1 are respectively provided by the random encoder of the hippocampus model and the trained encoder of the k-sparse autoencoder.

### Hopfield network

The CA3 autoassociative network is a Hopfield network [29]. The update rule of the model is

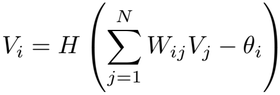

where H is the Heaviside function. If the units are updated one at a time, each update reduces a cost function called energy.

The goal of the network is to store a set of *M* binary patterns {*ξ*^*µ*^ | *µ* ∈ ⟦1, *M*⟧} in the connection weights {*W*_*ij*_ | (*i, j*) ∈ ⟦1, *N*⟧^2^} such that they become stable states of the network. Since the energy only decreases or remains constant when iterating through the network’s dynamics, the stable states of the network are the local minima of the energy.

The memory patterns are biased, because the mean activity *p* in CA3 deviates from 0.5 (Table 1).

Therefore, the weights are given by

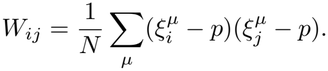

The activation thresholds are optimized to maximize the storage capacity of the model [30], i.e.

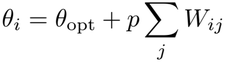

where 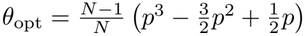. This optimal threshold is derived in S1 Appendix following Montazeri and Schmidt [30].

Besides the memory patterns, the zero state is a stable attractor which has higher energy than the memory patterns [29]. Indeed, if the network is in the zero state and *θ*_*i*_ *>* 0, according to the update rule,

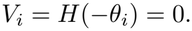

Therefore, any pattern that is not sufficiently similar to any of the memory patterns may converge to the zero state. The similarity between two patterns ***x*** and ***y*** is measured with the Pearson correlation coefficient, defined as

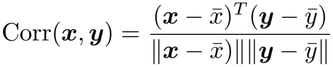

where 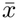 and 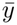 are respectively the means of ***x*** and ***y***. We derive the minimum correlation a pattern must have with one of the memory patterns to converge to it in S1 Appendix.

### Training

The PCN is trained on the well-known MNIST dataset, a benchmark dataset which consists of greyscale images of handwritten digits from 0 to 9. The simplicity of the dataset makes it a good starting point to test our model on real world data. The dataset is divided into training, validation, and test sets after normalization of the images. The validation set is used to evaluate the model during training and for hyperparameter tuning. After training, we evaluate the model on the test set.

An exponential learning rate scheduler was used to prevent instability issues during training. This scheduler reduces the learning rate *β* by a multiplicative factor *γ <* 1 at each epoch of training, i.e.

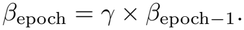

Hyperparameter values are chosen following our previous work [21] and summarized in S1 Table. Similarly, the size of the VC layer is determined by minimizing the variational free energy for a PCN model with *L* = 1 using grid search.

Patterns in EC are obtained by inferring the activity of the top layer in the PCN model given an image in the bottom layer. The k-sparse autoencoder is trained on the EC patterns of the whole training set for 100 epochs with a learning rate of 100. The encoder of the k-sparse autoencoder then provides the teaching signal to the CA3-CA1 heteroassociation. In this way, a subset of 64 MNIST images from the training set are stored as memory patterns in the CA3 autoassociative network and the heteroassociations EC-CA3 and CA3-CA1. The heteroassociations are trained for 10 epochs with learning rates of 400 and 0.04, respectively. These two learning rates are determined by minimizing the mean MSE after 10 epochs of training on the 64 memory patterns, averaged over 10 seeds (S2 Fig).

The size of EC is set to 300 to ensure that the size of CA3 is large enough to ensure the stability of the memory patterns stored in the Hopfield network (S1 Appendix). Indeed, the number of neurons *N* in each hippocampal region and in EC is set as the number of neurons in the analog rat region [31], scaled down by a factor *γ* = 2.7 × 10^−3^. Network sizes are summarized in Table 2.

**Table 2.** Summary of network sizes.

| Layer | Size |
|---|---|
| LGN | 784 |
| VC | 550 |
| EC | 110000γ = 300 |
| DG | 1200000γ = 3273 |
| CA3 | 250000γ = 682 |
| CA1 | 390000γ = 1064 |

### Recall and replay

When the network is driven by an image in LGN, the latent states of the PCN model are updated following equations 5 and 6 until convergence or until a maximum number of iterations *T*_max_ is reached. Convergence occurs when the relative change in the norm of the latent state ***ϕ***_***l***_ is smaller than a threshold *ϵ*, i.e.

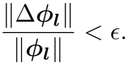

The converged representations in VC and EC are hierarchical predictive representations of the image. In particular, the representation in VC is predictive of the image, as the prediction ***W***_**0**_***ϕ***_**1**_ is a reconstruction of the image. The representation in EC is given as input to the hippocampal model, where it can be stored.

During memory recall or replay, the hippocampus can output the representation of a stored episode in EC to be reinstated in the neocortex. When the PCN is driven by a representation in EC, the VC converges to the reinstated representation following equation 5. As the PCN could also be presented with an input in LGN, the representation in VC is protected from ascending input in LGN by setting the inverse covariance, also called precision, **Σ**_**0**_^−1^ in the LGN to 0, preventing the prediction errors in LGN from influencing the activity in VC. Then, the prediction ***W***_**0**_***ϕ***_**1**_ based on the reinstated representation ***ϕ***_**1**_ in VC corresponds to the reinstated image.

Replay encompasses experience replay and generative replay, which are two forms of internally generated activity in the hippocampus. We model replay as originating from CA3 or CA1. Experience replay corresponds to the retrieval of a pattern from a memory buffer associated with CA3, whereas generative replay results from a sampling process in CA1, as described in the next paragraph. The resulting patterns in CA3 or CA1 are then decoded to the EC.

During generative replay, we sample from the EC net input space of CA1, i.e., the space of activities arising from EC input before applying the kWTA mechanism

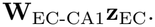

We fit a multivariate Gaussian distribution to each class in the EC net input space of CA1, by estimating its mean and covariance from training samples belonging to each class. Then, CA1 samples from each class can be generated by sampling the corresponding Gaussian distribution before applying the kWTA mechanism. It makes sense to sample from CA1 net inputs rather than CA1 directly, because of the shape of their empirical distributions (S1 Fig).

During recall, the network is presented with a corrupted version of one of the memory patterns. The LGN layer is fixed to that corrupted input, and the VC and EC layers are allowed to converge following equations 5 and 6. The inferred EC representation is then used as input to the hippocampal model. This input is completed in the perforant path EC-CA3 and in the CA3 Hopfield network, where synchronous dynamics are used. Indeed, in contrast to the original model, all units in the Hopfield network are updated simultaneously because there is no significant difference in results in comparison to asynchronous updates [32], but a great computational advantage. Then, similarly to experience replay, the output of CA3 is decoded back to EC.

It can be noted that even though recall and experience replay are triggered by different mechanisms, their output in EC is the same when pattern completion in CA3 succeeds during recall. Indeed, in both cases, a memory pattern is retrieved in CA3 and decoded in EC. The same EC representation is then reinstated in the neocortex.

## Results

### Encoding

We evaluate the pattern separation performance of the model. Pattern separation is performed by the encoder part of the hippocampus model. To evaluate this ability, we calculate the Pearson correlation coefficient between each pair of memory patterns in EC, DG, and CA3. For each projection onto DG and CA3 in the hippocampal model, we plot the output correlation as a function of the input correlation (Fig 4). In the left and right plots, most of the points lie below the diagonal, suggesting that DG decorrelates the input patterns in EC so that patterns are more separated in CA3 than they are in EC. The role of CA3 in pattern separation is less clear as there seems to be equally many points below and above the diagonal line in the middle plot. Therefore, we plot the histograms of the correlations in EC, DG, and CA3 (Fig 5). The histograms show that the correlations appear to shrink from EC to CA3, although the mean value for CA3 is slightly higher than that of DG. These results confirm that the hippocampal model performs pattern separation, and particularly that DG functions as a pattern separator.

**Fig 4.**
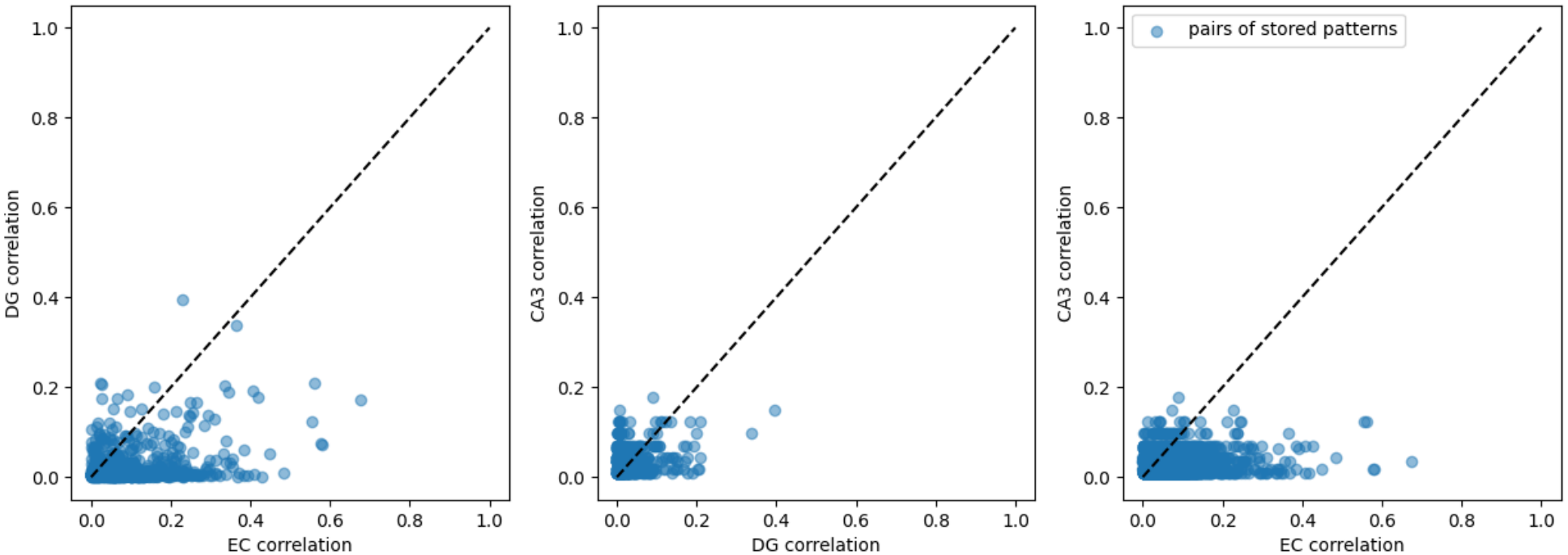
Relationships between input and output correlation between pairs of memory patterns for projections onto DG and CA3. The dashed lines represent the function *y* = *x*.

**Fig 5.**
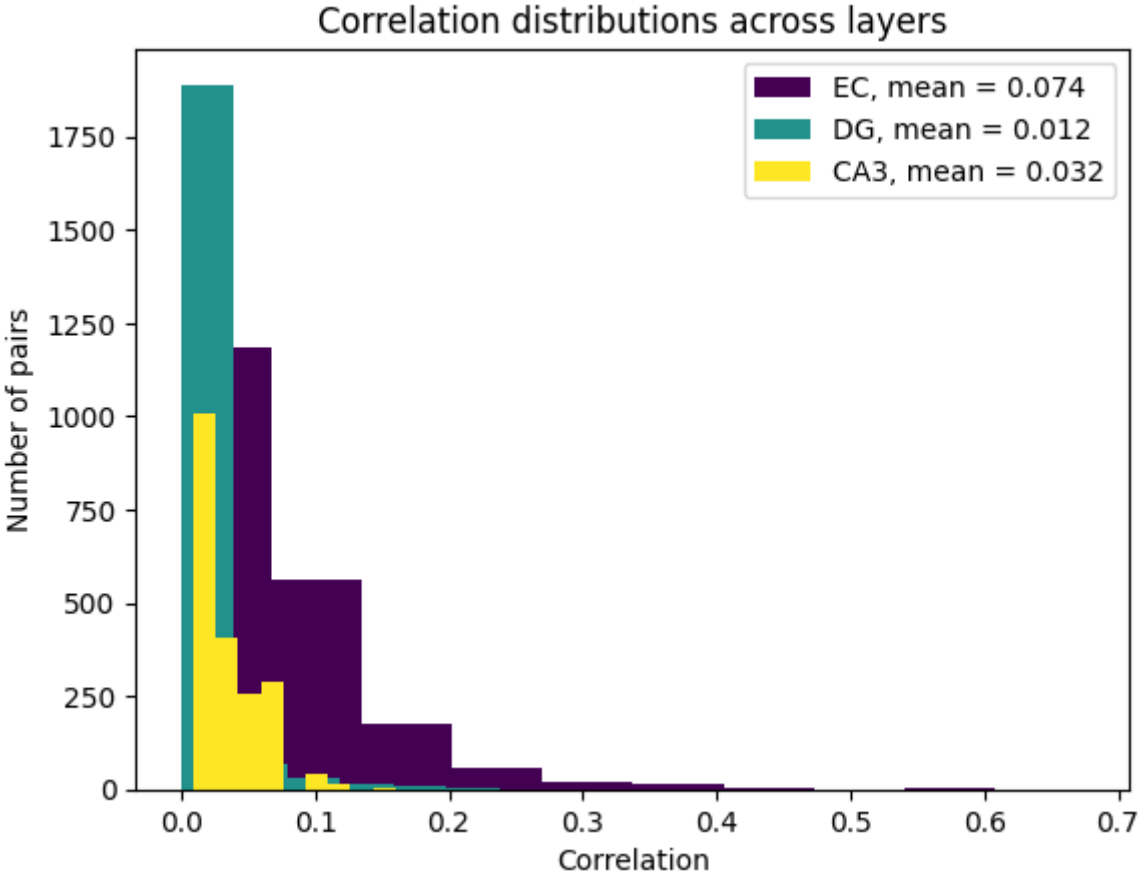
Histograms of the correlations between pairs of memory patterns in EC, DG and CA3. The mean correlation for each layer is indicated in the label of each histogram.

We also visualize the representations of the memory patterns in EC, DG, and CA3. Fig 6 shows that the class structure present in the EC is destroyed through the two successive random projections in the encoder.

**Fig 6.**
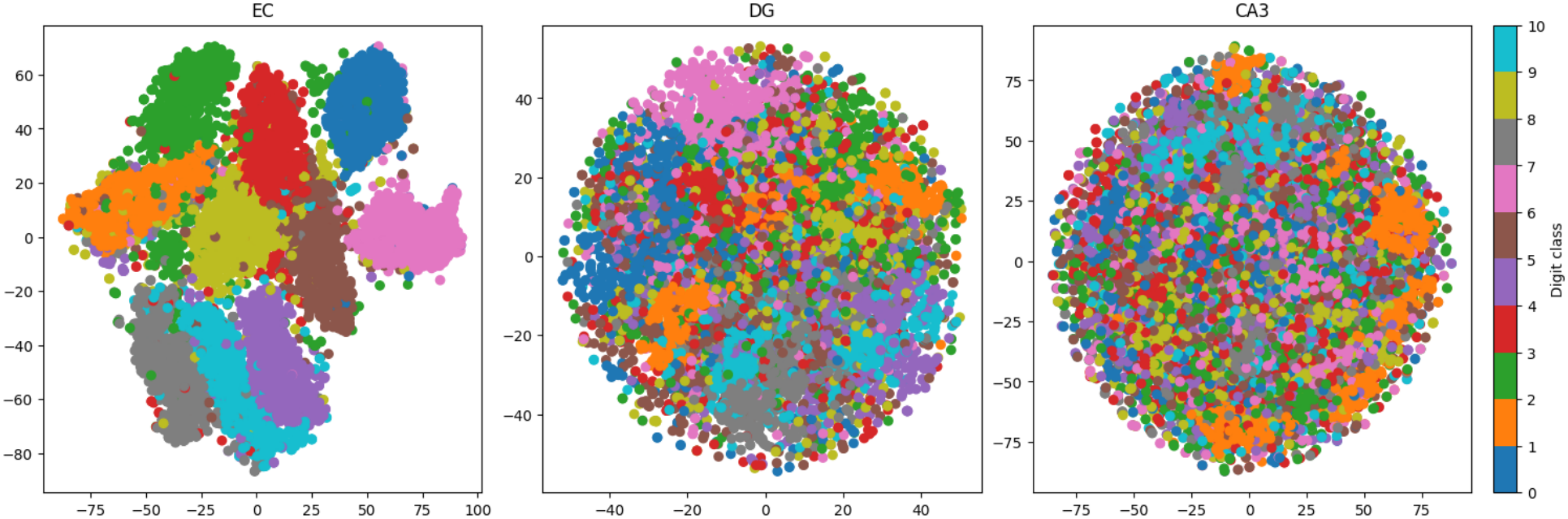
Visualization of the representations of test data using t-SNE across the layers of the hippocampal encoder. Each image from the test set is represented as a point in each of the three plots, colored according to its class.

This reflects the idea from the hippocampal memory indexing theory that the hippocampus serves to form an index of neocortical areas involved in the experience of an event [9]. Indeed, the sparse, pattern-separated code in CA3 does not contain any categorical structure, unlike the neocortex, allowing images to be represented very differently from each other, even if they look similar.

Then, we study the decodability of the obtained sparse, pattern-separated CA3 representations by modelling the decoder part of the hippocampus model as a MLP decoder with a hidden layer that has the same width as the bottleneck layer of the k-sparse autoencoder. For each training image ***x***, the PCN infers the corresponding representation ***h***_**2**_ in EC. The encoder part of the hippocampus then outputs the representation ***h***_CA3_ corresponding to ***h***_EC_ = ***h***_**2**_. The MLP decoder is trained to associate each input ***h***_CA3_ with the target ***h***_EC_. We quantitatively and qualitatively evaluate its predictive performance after training it on subsets of the MNIST dataset of different sizes.

Quantitatively, we evaluate the MSE loss on the training and validation sets, as expressed in equation 7, where ***ĥ***_EC_ = *f*_MLP_(***h***_CA3_) and ***h***_CA3_ is the representation in CA3 corresponding to an image ***x*** from the training set or the validation set. As the number of training samples increases, the training loss increases and the validation loss decreases, until the two losses converge to the same value (Fig 7).

**Fig 7.**
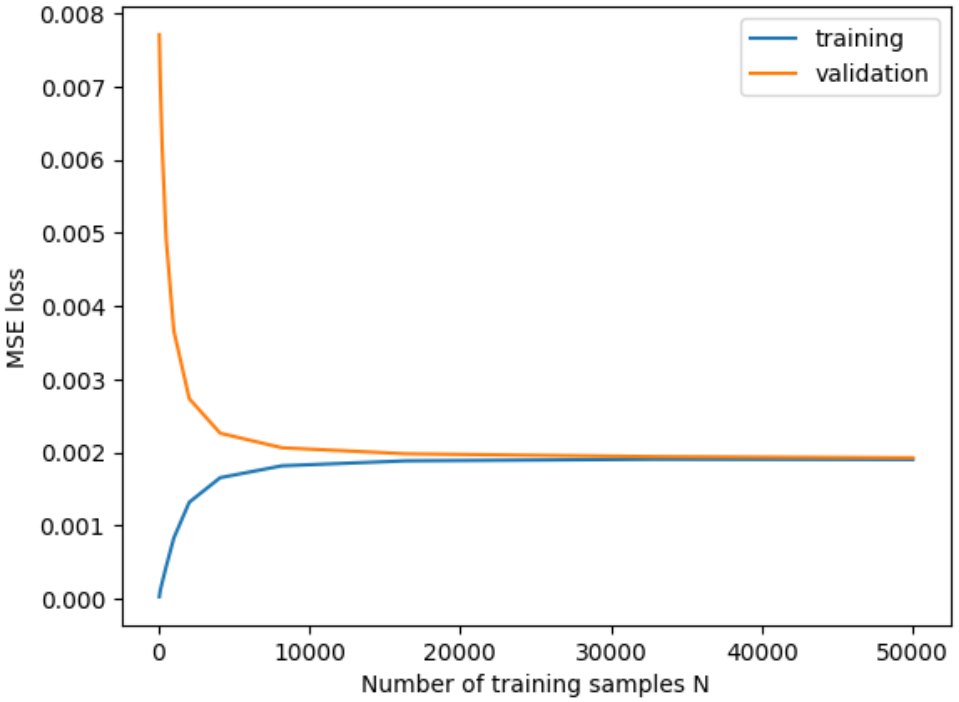
Training and validation losses of the MLP decoder for different training set sizes.

Qualitatively, we focus on the decoders trained on the smallest and largest dataset sizes, 64 and 50000. We visualize replayed images decoded from the PCN by setting the top layer ***h***_**2**_ to the original and predicted EC representations, ***h***_EC_ and ***ĥ***_EC_, corresponding to examples of training and validation images (Fig 8).

**Fig 8.**
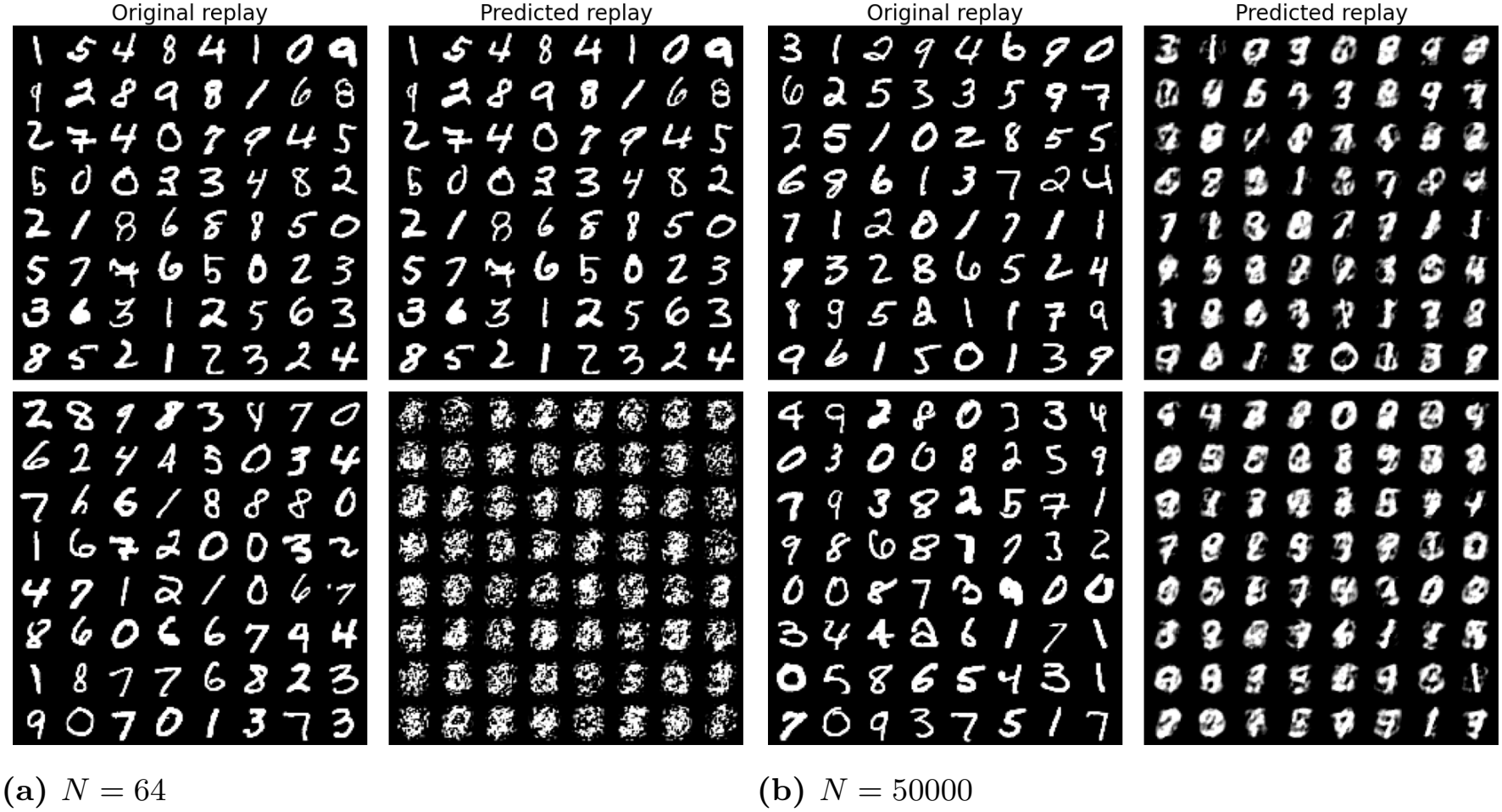
The original and predicted EC representations are replayed in the PCN, and the replayed images are visualized. The predictions are made by a MLP decoder trained to predict EC from CA3 using (a) 64 images and (b) 50000 images. Predictions are based on CA3 representations corresponding to images from the training (top row) and validation sets (bottom row).

When the decoder is trained on a small number of training samples, it memorizes the associations of the training samples, but does not generalize (Fig 8a). When the training set is larger, the decoder generalizes better, but the training samples are not memorized as well (Fig 8b).

In addition, we generate novel images in each class by generating samples from CA3, using the same method as for generative replay in CA1, and decoding them using the same two MLP decoders. The generalization performance of the decoder appears to correlate with the quality of the generated images (Fig 9). Indeed, the overfitting decoder is not able to generate meaningful images (Fig 9a), contrary to the decoder that generalizes better (Fig 9b). However, the latter does not perfectly generate from a single class and seems to confuse some of the classes. Indeed, its validation loss remains significant, as shown by the difference between the predicted and ground truth images (Fig 8b). The limited generalization performance of the decoder could be due to the sparse, pattern-separated coding of CA3, as analyzed below.

**Fig 9.**
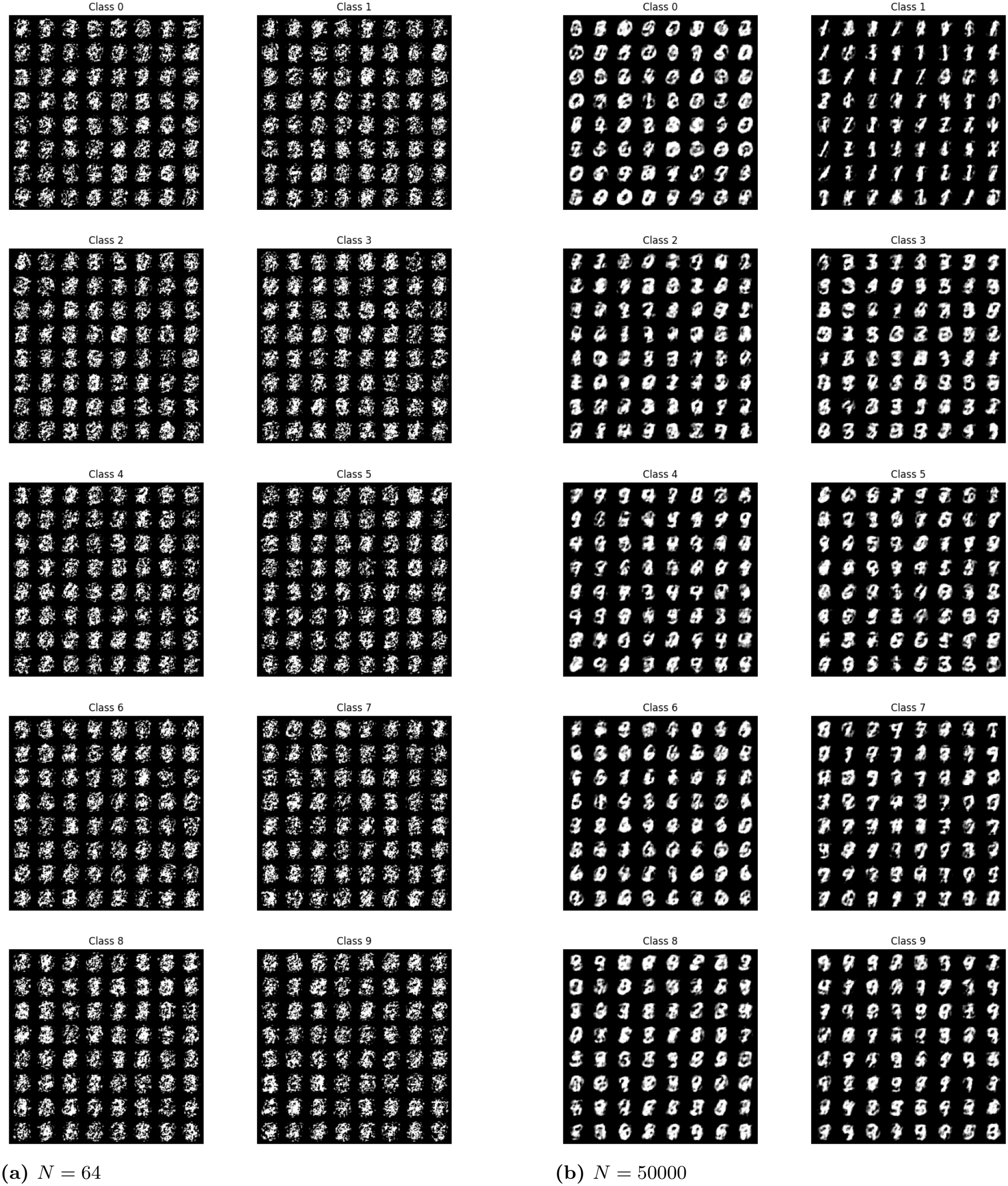
Images generated by replay from CA3 using the MLP decoder trained on (a) 64 images and (b) 50000 images.

Finally, we study the influence of the sparseness of DG and CA3 on the validation loss of the MLP decoder trained on the full MNIST training set and on the average correlation between pairs of memory patterns in CA3. Increasing the sparseness of DG and CA3 decreases the average correlation between CA3 patterns and increases the validation loss of the decoder (Fig 10). This reflects the idea from the Hebb-Marr framework that DG implements pattern separation with a sparse code by decorrelating its input patterns, so that representations in CA3 are well separated for storage in the autoassociative network of CA3. In addition, our result suggests that the sparseness of CA3 also contributes to pattern separation. This decorrelation in CA3, which enables CA3 to better memorize patterns, is associated with a decreased generalization performance. Indeed, decorrelation may destroy the common structure across patterns, making it harder for a decoder to generalize (Fig 6).

**Fig 10.**
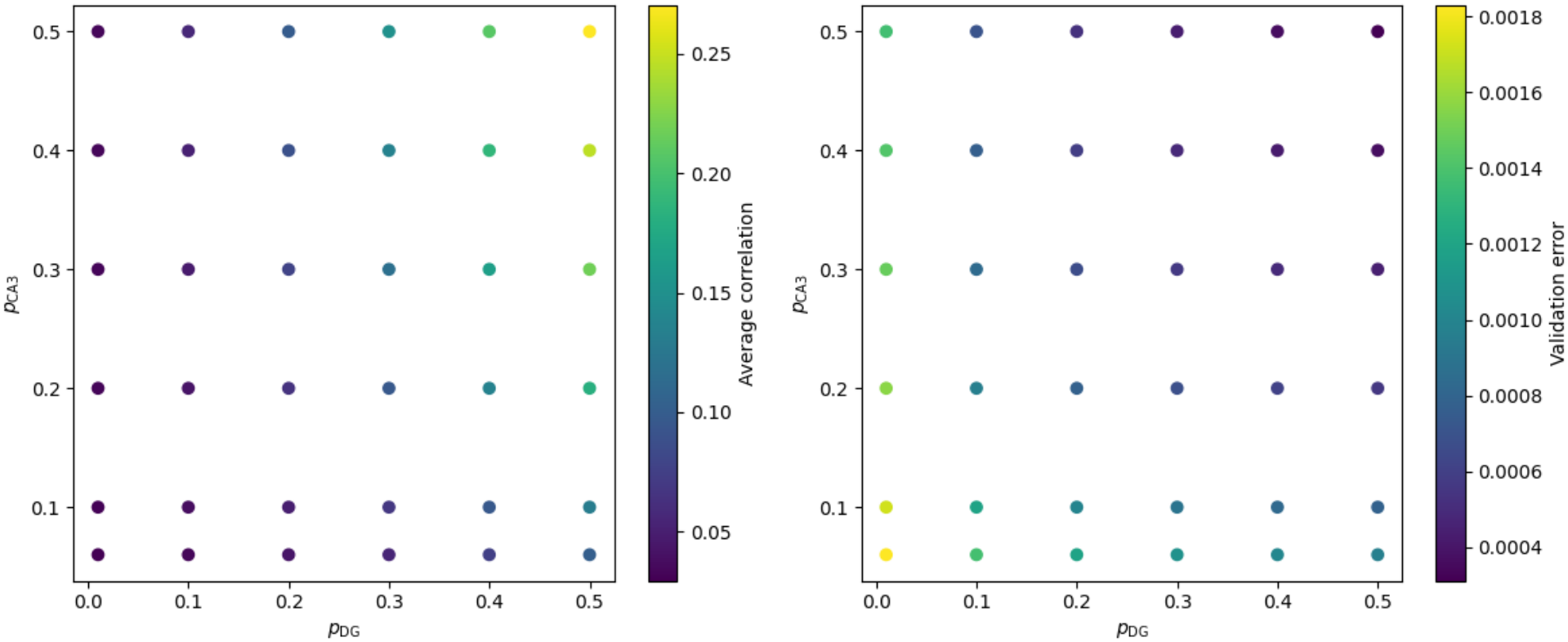
Influence of the sparseness of DG and CA3 on the validation loss of the MLP decoder and the average correlation between patterns in CA3. The level of sparseness *p* in a layer is the proportion of active neurons, so the lower the number, the sparser the layer. In each plot, the data point with the lowest levels of sparseness (bottom left point) corresponds to the values of the hippocampal model (Table 1).

### Pattern completion

Pattern completion is ensured by the perforant path EC-CA3 and the CA3 Hopfield network. We present the PCN with a version of each of the 64 images stored in memory in which the bottom half is missing, infer the corresponding EC representations, and predict the patterns in CA3 using the EC-CA3 pattern associator, before calculating the correlations between the predictions and the CA3 representations of the original images.

The relationship between EC and CA3 correlations between predictions based on incomplete images and the representations corresponding to the complete images is plotted in Fig 11. Most of the points lie above the diagonal line, meaning that the perforant path EC-CA3 performs pattern completion. However, the CA3 correlations remain below 1, suggesting that the predicted CA3 representations based on incomplete images can be seen as distorted versions of the original CA3 patterns. Whether the Hopfield network is able to retrieve the original CA3 patterns based on these distorted versions depends on the correlations between the distorted and original patterns.

**Fig 11.**
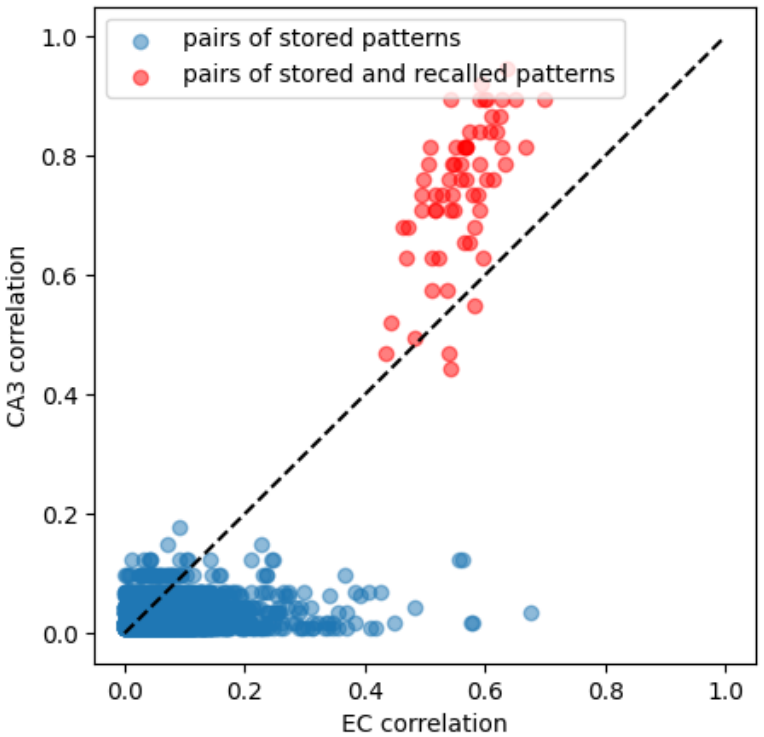
Relationship between EC and CA3 correlation between pairs of stored patterns (blue) and pairs of stored versus recalled patterns (red). Pairs of stored and recalled patterns correspond to the memory patterns and their predictions based on incomplete versions of the images stored in memory. The dashed line represents the curve *y* = *x*.

The predictions for CA3 based on the incomplete images are given as input to the Hopfield network. We examine which of the memory patterns are actually retrieved by the Hopfield network. Only 4 out of the 64 memory patterns get predictions based on incomplete images that are insufficiently correlated with the original CA3 patterns to be completed by the Hopfield network. They are the patterns whose correlations with the predicted patterns are lower than 0.5, consistent with our analytical estimation (S1 Appendix).

### Decoding

The CA3 representations retrieved by the Hopfield network are decoded to EC with the decoder part of the hippocampal model and then reinstated in the PCN. The recalled images look very similar to the original images, although a bit smoothed, except 4 of them, which were not successfully retrieved by the Hopfield network (Fig 12).

**Fig 12.**
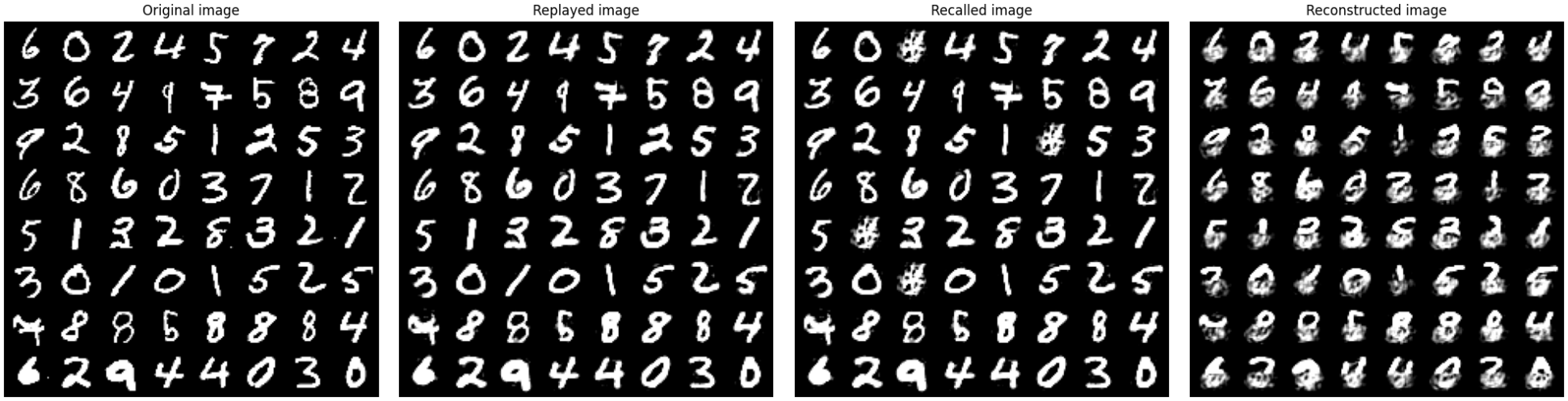
Replayed, recalled and reconstructed images are compared to the original images.

We also evaluate experience replay. Quantitatively, we calculate the correlation between the replayed and original patterns in CA1, EC, VC and LGN. The correlations between replayed and original patterns decrease from CA1 to EC, but then increase in VC and LGN (Fig 13). Qualitatively, we visualize the images resulting from experience replay of the 64 memory patterns (Fig 12). As expected, the replayed images are the same as the recalled images, except for the 4 memory patterns that could not be retrieved by the Hopfield network. The k-sparse autoencoder can also be used to perform pattern completion without involving CA3. Indeed, when presented with the EC representation of a corrupted image, the autoencoder outputs a reconstruction, which is closer to the EC representation of the original image. In comparison with the images recalled by CA3, the bottom half of the images reconstructed by the k-sparse autoencoder based on the incomplete images are much blurrier (Fig 12).

**Fig 13.**
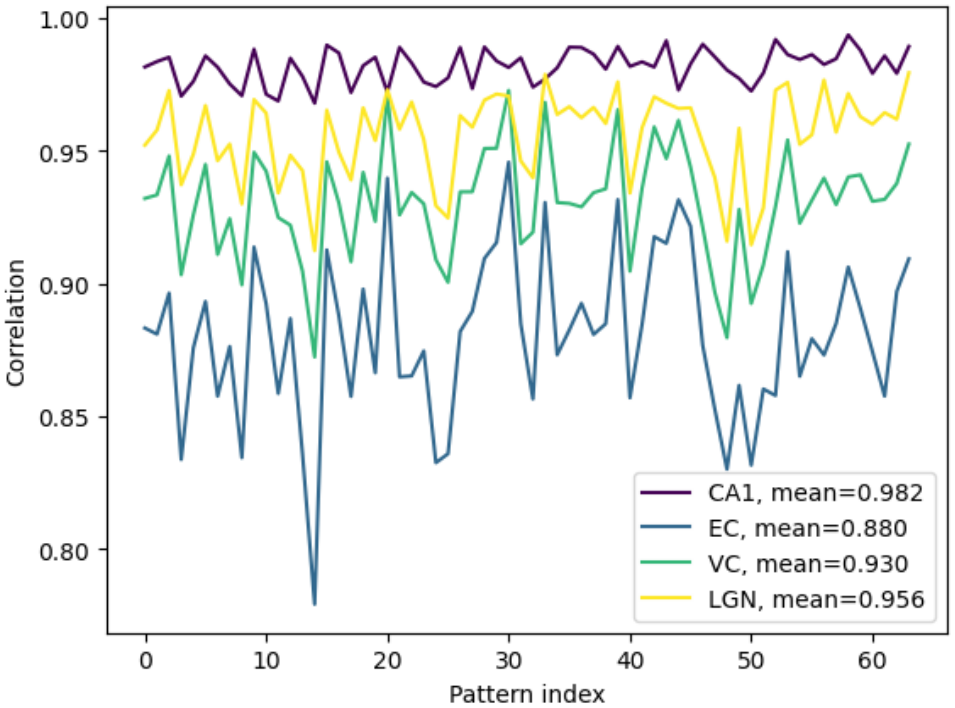
Pearson correlation coefficient between the replayed and original patterns in CA1, EC, VC, and LGN. The mean value averaged across the 64 memory patterns is given in the label of each layer.

Generative replay in the hippocampus only depends on the k-sparse autoencoder because it originates from CA1. We show examples of images generated by generative replay, along with their representations (Fig 14). The latent spaces of EC net inputs are well separated according to the class, similarly to the space of CA1 activations. Therefore, sampling from the EC net input space during generative replay results in recognizable examples of each class (Fig 14c). Most of the generated samples appear to fall within the right class manifolds in CA1 and in the PCN layers (Fig 14a, 14b).

**Fig 14.**
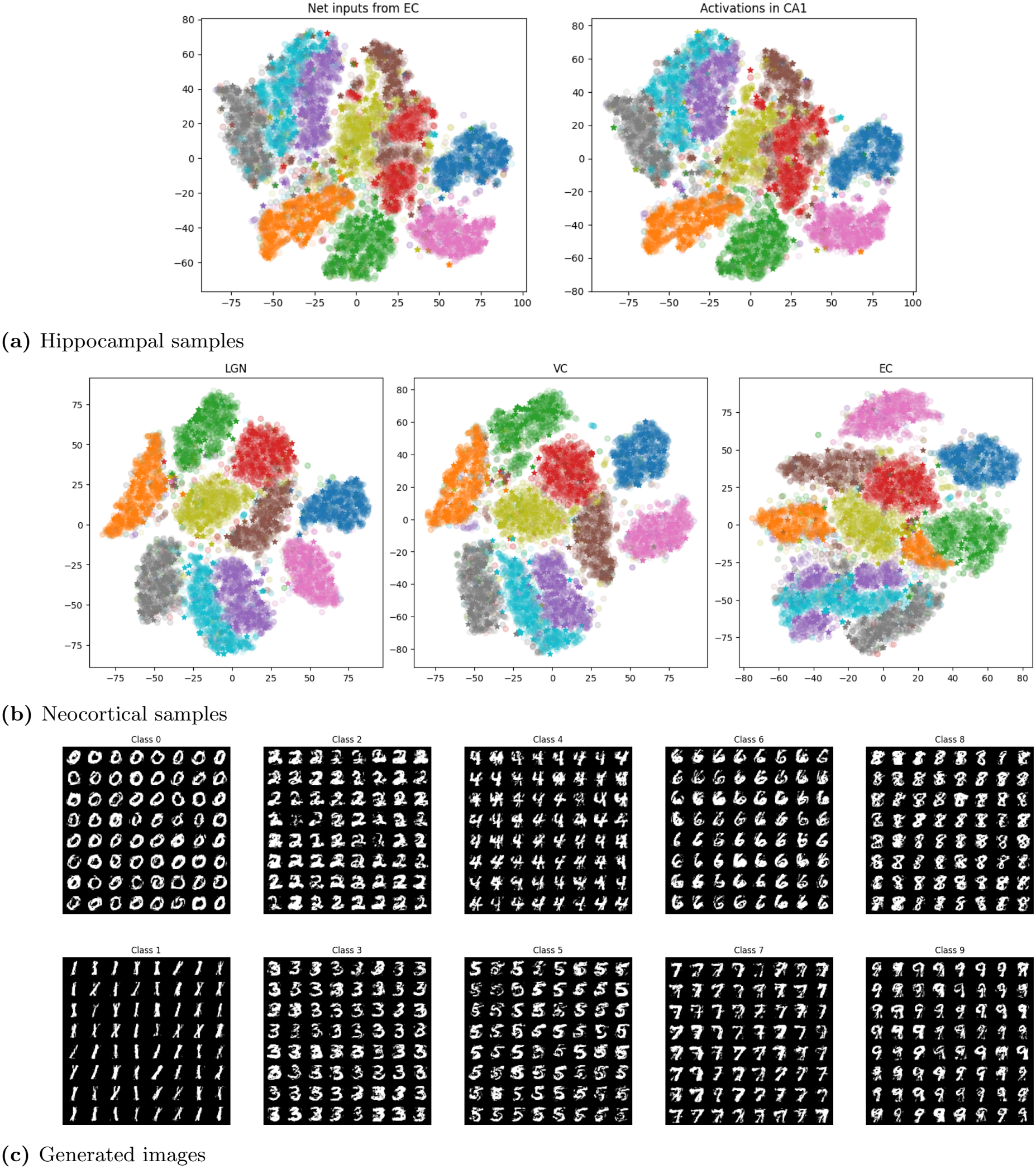
Generative replay from CA1 to the neocortex. Samples generated by replay (star-shaped markers) are visualized in 2D using t-SNE, along with samples from the test set (circle markers), in the spaces of (a) EC net inputs to CA1 and CA1 activations, and (b) LGN, VC, and EC activations. Each sample is represented as one data point in each space, colored according to the class. (c) Examples of images generated by replay for each class.

### Representation of class structure

The visualizations of the latent space representations in EC, DG, CA3 (Fig 6) and CA1 (Fig 14a) qualitatively suggest that the class structure is destroyed from EC to CA3 and then restored in CA1, supporting the role of CA1 as a translator between hippocampal and cortical representations. To confirm this result quantitatively, we perform a representational similarity analysis in each of the hippocampal regions for the 64 stored images. Whereas DG and CA3 show little sensitivity to class structure, CA1 seems to represent images belonging to the same class more similarly than images belonging to different classes, reflecting the class structure present in the representations in EC (Fig 15). An estimate of the sensitivity to class structure is calculated by subtracting the average correlation between images from the same class from the average correlation between images from different classes (Table 3). This estimate Δ*r* is higher in CA1 than in DG and CA3, confirming that CA1 is more sensitive to class structure. This result is consistent with neuroimaging findings showing that CA1 is the only hippocampal region that shows significant within- versus between-category pattern similarity [33].

**Table 3.**
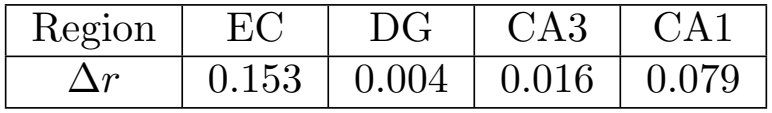
Estimated sensitivity to class structure.

**Fig 15.**
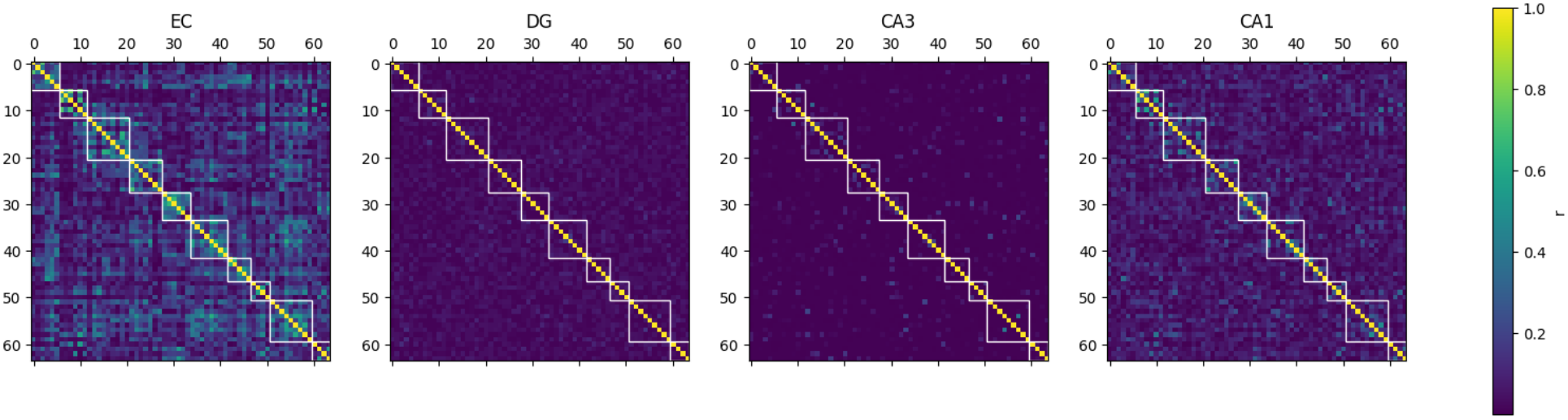
Representational similarity matrices in response to the 64 stored images. Heatmaps represent the Pearson correlation coefficient *r* between two patterns. Each image appears in the rows and columns of the heatmaps. White boxes demarcate images belonging to the same class.

## Discussion

### Conclusion

We proposed a neocortical-hippocampal network model that relates memory replay and recall to the underlying anatomy, using the MNIST dataset. This model combines a predictive coding model of the neocortex with a novel ANN model of the hippocampus based on the Hebb-Marr framework. The hippocampal model has the structure of an autoencoder with input and output in EC. The encoder maps each experience in EC to a sparse, pattern-separated representation in CA3, akin to an index to the experience. The decoder then translates this hippocampal memory index representation back to the cortical representation in EC.

In the encoder, DG functions as a pattern separator, which decorrelates its dense, overlapping inputs into sparse, pattern-separated representations that are better suited for storage in CA3. These pattern-separated representations can be seen as forming indices of neocortical areas involved in the experience of events, in accordance with the hippocampus memory index theory. We found that the sparseness in DG and CA3 contributes to the decorrelation in CA3, but limits the ability of a decoder trained to invert the mapping from EC to CA3 to generalize. This suggests that CA3 representations may be optimized for storage, at the expense of generalization, in accordance with the CLS theory. As a result, we found that CA3 has a limited ability to generate novel patterns. Additional experiments with the more complex CIFAR-10 dataset (not included here) showed that learning a generalizable inverse of the mapping from EC to CA3 becomes impossible, even when adding more hidden layers to the decoder, preventing the generation of realistic images from CA3. However, CA3 supports the recall and replay of memory patterns.

In the decoder, CA1 functions as a hippocampus-to-cortex translator, which, akin to the cortex, is capable of extracting regularities. Indeed, CA1 seems to learn representations that are of intermediate nature between the hippocampus and the neocortex, because its sensitivity to class structure is higher than that of the other hippocampal subfields, consistent with experimental data, but lower than that of the EC. Its similarity with the neocortex allows it to reconstruct incomplete patterns and to generate novel patterns based on semantic memory.

Consistent with the updated CLS framework [22], our work supports the view that the neocortex specializes in generalization, whereas the hippocampus has a dual role in memorization and generalization. Additionally, using a PCN model of the neocortex, our work extends the CLS models to realistic sensory inputs to account for generative replay, going beyond episodic memory. Thus, our work bridges two types of computational models that remained separated in the literature, i.e., models of episodic memory and models of replay. Overall, our work suggests that experience replay and generative replay are implemented in complementary learning pathways in the hippocampus, providing insights into how the hippocampus contributes to memory and imagination.

### Biological relevance

In the brain, replay is thought to be triggered either by spontaneous activity in the hippocampus or by other brain regions such as the prefrontal cortex (PFC) [34, 35]. Our model does not intend to capture the generation mechanisms of replay, but to reflect their effects. On the one hand, experience replay starts in our model with the reactivation of a pattern in CA3, which could be the result of spontaneous activity in the hippocampus, but could also be influenced by the PFC. On the other hand, generative replay creates a pattern of a given class in CA1, and its class specificity could be related to the control of the PFC.

In our model, heteroassociations require multiple epochs of training to memorize the training patterns. Biologically, this could be implemented with synaptic plasticity induced by theta sequences. Indeed, during locomotion, place cells fire in the same order as in the behavioral sequence but in a compressed manner, during theta oscillation [36]. These compressed sequences are called theta sequences. In each cycle of the theta oscillation, successive cell assemblies emit spikes within brief time windows conducive to synaptic plasticity. These cell assemblies are made of place cells that have highly similar fields. Thus, consecutive snippets of the behavioral sequence are repeated fast in successive theta cycles. Therefore, each pattern in a sequence is repeated multiple times in successive theta cycles as part of a different snippet of the behavioral sequence.

The TSP and MSP are trained on a different number of patterns, due to the storage capacity limitations of the CA3 Hopfield network. However, the storage capacity of CA3 could be increased by replacing the classical Hopfield network with a modern variant with exponential capacity, called Dense Associative Memory [37] or modern Hopfield network [38], without affecting the conclusions of this study. Even though the naive implementation of modern variants of the Hopfield network is not biologically plausible, more biologically plausible implementations were proposed recently [39, 40]. However, as suggested by the evidence of neuromodulation of synaptic plasticity in the hippocampus [41–43], the hippocampus must still have an efficient storage strategy that selects relevant experiences to be stored. If storage indeed occurs in CA3 as assumed by the Hebb-Marr framework, our model predicts that neuromodulation should prioritize salient experiences to be stored in CA3.

Finally, the k-sparse autoencoder is trained with backpropagation, which is historically considered to be biologically problematic. However, biologically plausible approximations to backpropagation exist [44]. In our model, the autoencoder could be replaced by an additional layer in the PCN model of the neocortex. Sparseness constraints in CA1, but also in the neocortex [45, 46], could be enforced either artificially with a regularization term [2, 47] or in a biologically plausible way using inhibitory neurons [48].

### Future work

This work should be developed by extending the model to more realistic tasks. First, the PCN model should be scaled to more complex datasets. Additional experiments with the CIFAR-10 dataset shows that because the classes are overlapping in the EC space, they also overlap in the CA1 space, making image generation challenging. Indeed, the visual cortex is represented as a single layer in our model, and previous experiments suggest that adding more layers to the model may increase the class separability of the representations with the CIFAR-10 dataset [21]. Then, the hippocampus model should be extended by adding an input from the medial EC representing the location of the agent and by taking into account sequential inputs. This would make it possible to evaluate the model on navigation tasks. Preliminary experiments in this direction have shown that place-like cells emerge in all hippocampal subfields when grid cells are given as input to the hippocampus model.

## Supporting information

**S1 Appendix. Hopfield network with biased memory patterns.**

**S1 Table. Hyperparameter values for the PCN model**.

**S1 Fig. Histograms of the net input from EC to CA1 and the activations in CA1 using the training data**.

**S2 Fig. Grid search for the learning rates of the heteroassociations**. Mean MSE of the pattern associators on the 64 training patterns for different learning rates. The line represents the mean values averaged over 10 seeds, and the shaded area represents the standard deviation. A: EC-CA3. The optimal learning rate is 400, although the mean MSE is almost flat for learning rates higher than 10^−2^. B: CA3-CA1. The optimal learning rate is 0.04, although the mean MSE is almost flat for learning rates lower than 0.4.

## Acknowledgments

We thank Yinshang Wu and Mohammed Belhassen Charbaji for their contributions to previous work on the PCN model, as well as Paul Picard for additional experiments exploring extensions of the current model.

## Notes

### Competing Interest Statement

The authors have declared no competing interest.

## References

1. McClelland JL, McNaughton BL, O’Reilly RC. Why there are complementary learning systems in the hippocampus and neocortex: insights from the successes and failures of connectionist models of learning and memory. Psychological review. 1995;102(3):419.

2. Rao RP, Ballard DH. Predictive coding in the visual cortex: a functional interpretation of some extra-classical receptive-field effects. Nature neuroscience. 1999;2(1):79–87.

3. Friston K. Learning and inference in the brain. Neural Networks. 2003;16(9):1325–52.

4. Salvatori T, Song Y, Hong Y, Sha L, Frieder S, Xu Z, et al. Associative memories via predictive coding. Advances in Neural Information Processing Systems. 2021;34:3874–86.

5. Fontaine L, Alexandre F. Semantic and episodic memories in a predictive coding model of the neocortex. In: 2025 International Joint Conference on Neural Networks (IJCNN). IEEE; 2025. p. 1–9.

6. Barron HC, Auksztulewicz R, Friston K. Prediction and memory: A predictive coding account. Progress in neurobiology. 2020;192:101821.

7. Marr D. Simple memory: a theory for archicortex. Philosophical Transactions of the Royal Society of London B, Biological Sciences. 1971;262(841):23–81.

8. Treves A, Rolls ET. Computational analysis of the role of the hippocampus in memory. Hippocampus. 1994;4(3):374–91.

9. Teyler TJ, DiScenna P. The hippocampal memory indexing theory. Behavioral neuroscience. 1986;100(2):147.

10. Ketz N, Morkonda SG, O’Reilly RC. Theta coordinated error-driven learning in the hippocampus. PLoS computational biology. 2013;9(6):e1003067.

11. Rolls ET. A model of the operation of the hippocampus and entorhinal cortex in memory. International Journal of Neural Systems. 1995;6:51–70.

12. Jahnke S, Timme M, Memmesheimer RM. A unified dynamic model for learning, replay, and sharp-wave/ripples. The Journal of Neuroscience. 2015;35(49):16236–58.

13. Ji Z, Chu T, Dong X, Yu C, Bush D, Burgess N, et al. Dynamical modulation of hippocampal replay through firing rate adaptation. Nature Communications. 2026;17(1):1282.

14. Liu C, Todorova R, Tang W, Oliva A, Fernandez-Ruiz A. Associative and predictive hippocampal codes support memory-guided behaviors. Science. 2023;382(6668):eadi8237.

15. BuzsÁk G. Memory consolidation during sleep: a neurophysiological perspective. Journal of sleep research. 1998;7(S1):17–23.

16. Schacter DL, Addis DR, Hassabis D, Martin VC, Spreng RN, Szpunar KK. The future of memory: remembering, imagining, and the brain. Neuron. 2012;76(4):677–94.

17. Drieu C, Zugaro M. Hippocampal sequences during exploration: mechanisms and functions. Frontiers in cellular neuroscience. 2019;13:232.

18. Stoianov I, Maisto D, Pezzulo G. The hippocampal formation as a hierarchical generative model supporting generative replay and continual learning. Progress in Neurobiology. 2022;217:102329.

19. van de Ven GM, Siegelmann HT, Tolias AS. Brain-inspired replay for continual learning with artificial neural networks. Nature Communications. 2020;11.

20. Wang R, Frans K, Abbeel P, Levine S, Efros A. Prioritized generative replay. In: International Conference on Learning Representations. vol. 2025; 2025. p. 47151–69.

21. Fontaine L, Alexandre F. A predictive coding model for memory replay in the neocortex. In: 35th International Conference on Artificial Neural Networks ICANN 2026; 2026. .

22. Schapiro AC, Turk-Browne NB, Botvinick MM, Norman KA. Complementary learning systems within the hippocampus: a neural network modelling approach to reconciling episodic memory with statistical learning. Philosophical Transactions of the Royal Society B: Biological Sciences. 2017;372(1711):20160049.

23. Sučević J, Schapiro AC. A neural network model of hippocampal contributions to category learning. Elife. 2023;12:e77185.

24. Nakashiba T, Buhl DL, McHugh TJ, Tonegawa S. Hippocampal CA3 output is crucial for ripple-associated reactivation and consolidation of memory. Neuron. 2009;62(6):781–7.

25. Bricken T, Davies X, Singh D, Krotov D, Kreiman G. Sparse distributed memory is a continual learner. arXiv preprint arXiv:230311934. 2023.

26. Zhou Z, Schapiro AC. A gradient of complementary learning systems emerges through meta-learning. bioRxiv. 2025:2025-07.

27. Babadi B, Sompolinsky H. Sparseness and expansion in sensory representations. Neuron. 2014;83(5):1213–26.

28. Melchior J, Schiewer R, Wiskott L. Hebbian descent: A unified view on log-likelihood learning. Neural Computation. 2024;36(9):1669–712.

29. Hopfield JJ. Neural networks and physical systems with emergent collective computational abilities. Proceedings of the national academy of sciences. 1982;79(8):2554–8.

30. Montazeri A, Schmidt R. Robustness in Hopfield neural networks with biased memory patterns. bioRxiv. 2024:2024-10.

31. Cutsuridis V, Graham B, Cobb S, Vida I. Hippocampal microcircuits. Springer; 2010.

32. Hertz J, Krogh A, Palmer RG, Horner H. Introduction to the theory of neural computation. American Institute of Physics; 1991.

33. Schapiro AC, McDevitt EA, Rogers TT, Mednick SC, Norman KA. Human hippocampal replay during rest prioritizes weakly learned information and predicts memory performance. Nature communications. 2018;9(1):3920.

34. Chateau-Laurent H. Computational modeling of the interactions between episodic memory and cognitive control [PhD thesis]. Université de Bordeaux; 2024.

35. Mattar MG, Lengyel M. Planning in the brain. Neuron. 2022;110(6):914–34.

36. Skaggs WE, McNaughton BL, Wilson MA, Barnes CA. Theta phase precession in hippocampal neuronal populations and the compression of temporal sequences. Hippocampus. 1996;6(2):149–72.

37. Krotov D, Hopfield JJ. Dense associative memory for pattern recognition. Advances in neural information processing systems. 2016;29.

38. Ramsauer H, Schäfl B, Lehner J, Seidl P, Widrich M, Adler T, et al. Hopfield networks is all you need. arXiv preprint arXiv:200802217. 2020.

39. Krotov D, Hopfield J. Large associative memory problem in neurobiology and machine learning. arXiv preprint arXiv:200806996. 2020.

40. Kafraj MS, Krotov D, Latham PE. A biologically plausible dense associative memory with exponential capacity. arXiv preprint arXiv:260100984. 2026.

41. Lisman J, Grace AA, Duzel E. A neoHebbian framework for episodic memory; role of dopamine-dependent late LTP. Trends in neurosciences. 2011;34(10):536–47.

42. Palacios-Filardo J, Mellor JR. Neuromodulation of hippocampal long-term synaptic plasticity. Current opinion in neurobiology. 2019;54:37–43.

43. Tsetsenis T, Broussard JI, Dani JA. Dopaminergic regulation of hippocampal plasticity, learning, and memory. Frontiers in behavioral neuroscience. 2023;16:1092420.

44. Richards BA, Lillicrap TP, Beaudoin P, Bengio Y, Bogacz R, Christensen A, et al. A deep learning framework for neuroscience. Nature neuroscience. 2019;22(11):1761–70.

45. Cadena SA, Willeke KF, Restivo K, Denfield G, Sinz FH, Bethge M, et al. Diverse task-driven modeling of macaque V4 reveals functional specialization towards semantic tasks. PLOS Computational Biology. 2024;20(5):e1012056.

46. Rust NC, DiCarlo JJ. Balanced increases in selectivity and tolerance produce constant sparseness along the ventral visual stream. The Journal of Neuroscience. 2012;32(30):10170–82.

47. Olshausen BA, Field DJ. Emergence of simple-cell receptive field properties by learning a sparse code for natural images. Nature. 1996;381(6583):607–9.

48. Ororbia A, Kifer D. The neural coding framework for learning generative models. Nature communications. 2022;13(1):2064.

